# Mechanical memory and locally-aligned polar suppression generate self-organised aggregate elongation

**DOI:** 10.64898/2026.12.14.773809

**Authors:** Jiaqi Wei, Dominic Lynch, Chris Lorenz, Jeremy B.A. Green

## Abstract

Convergent extension (CE) drives tissue elongation through coordinated cell movements, yet how transient cell-cell interactions generate self-organised deformation without a prescribed axis remains unclear. Here, we developed minimal particle-based models to investigate two mechanically distinct mechanisms of aggregate elongation. First, we introduced bipolar mechanical reactivity (BMR), in which the orientation of a lost tensile link biases subsequent link formation along a remembered bipolar axis. In two dimensions, BMR generated elongation within a restricted parameter regime, although time-averaged analyses revealed that peak elongation was not consistently maintained. Restricting active link initiation at the aggregate boundary enhanced elongation and its persistence, particularly in larger aggregates. However, extending BMR to three dimensions, even with local polarity alignment, failed to produce robust axial elongation. We therefore developed a planar cell polarity (PCP)-inspired model in which locally aligned polarity suppresses tensile-link formation near the cell poles, preferentially allowing interactions in the transverse plane. This mechanism produced efficient and reliable three-dimensional elongation with modest curvature resembling that seen in experimental gastruloids, although performance depended strongly on angular selectivity. Together, these findings highlight the importance of dimensional geometry, contact turnover and boundary mechanics in self-organised CE, and propose a direct mechanistic connection between PCP-dependent Contact Inhibition of Locomotion and tissue elongation.

**Author Summary:** The work in this paper models two hypothesis for how an aggregate of embryonic cells can self-organise from a spherical to a rod shape, a process that has previously been demonstrated experimentally (in so-called “gastruloids”) and that mimics the axis formation of the vertebrate body. Building on experimentally demonstrated single-cell behaviours, we test two types of model. We show that tension-stimulated bidirectional pulling by cells on their neighbours is sufficient for self-organisation and elongation in 2D, but that this does not readily work in 3D. However, in 3D, bidirectional suppression of pulling, organised so that the suppressed directions are aligned in parallel (so-called nematic ordering) is highy efficient for self-organised elongation. This unites two previously unconnected cell behaviours: Contact Inhibition of Locomotion (i.e. suppression of tensile protrusions in motile cells) and Planar Cell Polarity (i.e. nematic ordering). This satisfyingly explains the requirement for the well-known “Wnt-PCP Pathway” in both behaviours as well as the generation of orthogonality (itself a long-standing mystery) by a negative rather than positive effect on protrusive cell behaviours.

## Introduction

In developing embryos and stem-cell-derived organoids, biological form emerges when many cells convert local interactions into coordinated deformation. A particularly widespread example is convergent extension, in which a tissue narrows along one axis while lengthening along another, often without a corresponding increase in tissue volume. Polarised migration and cell intercalation drive this process during gastrulation, body-axis elongation and neural-tube morphogenesis, although the balance among behaviours differs between tissues and species [1–4]. Gastruloids are artificial embryonic cell aggregates that undergo self-organised convergent extension, demonstrating that CE can be tissue-autonomous and robust. Gastruloids can break symmetry, establish embryonic axes and elongate without the complete set of extra-embryonic structures present in vivo [5–7]. Convergent extension thus poses a general multiscale problem: how can short-lived, micrometre-scale contacts between neighbouring cells generate persistent, tissue-scale order in a structure whose global axis has not been prescribed? Experimental studies increasingly describe convergent extension as a distributed mechanical process. Cells polarise protrusions, remodel cadherin contacts and coordinate crawling with junctional contraction; these behaviours can reinforce one another through adhesion and force transmission [8–10]. Planar cell polarity (PCP) provides an orientational cue across tissues, but its downstream mechanical output is context dependent and can include biased protrusion formation, junction remodelling and directed migration [11–13]. Moreover, the mechanistic connection between PCP and these mechanical behaviours remains poorly understood. Local C-cadherin loading can itself induce protrusive activity and migration away from the loaded contact [14], suggesting that a mechanical event may change how a cell engages with later neighbours.

Computational models can isolate such causal questions by changing one rule at a time and provide a useful tool for testing mechanical hypotheses for collective cell behaviours [15, 16]. An important Cellular Potts (lattice-based) model of tissue convergent extension by Belmonte and Glazier represented the directional pulling of cells on one another (i.e. lamellipodial and filopodial tension) as “links” between nearby cells [17]. This model showed that such links were sufficient to drive CE in 2D and 3D and used a prescribed polarity axis in its reference simulations to constrain link orientation and included synchronous, periodic removal of all links, which is unlikely to reflect protrusion turnover in vivo. Mechanical-feedback variants also allowed collective polarity alignment to emerge [17].

Two more recent models have successfully added self-organisation to gastruloid elongation. The first, by de Jong et al., was built directly upon the Belmonte-Glazier model and showed that active local polarity alignment (“Vicsek dynamics”) combined with a “double-cone” constraint on link direction could produce self-organised elongation in their two-dimensional simulations [18]. The particle-based comparisons below test whether the same polarity-to-link relationship remains sufficient in a different mechanical framework. The second used a particle-based model (in which each cell is represented by a point with surrounding isotropic repulsion volume with an adhesion zone just outside it) [19]. This model extended a previous model for epithelia [20] and represented two polarity vectors coupled through orientation-dependent interactions and local alignment torques [19]. This study provided detailed experimental evidence for cell nuclear shape alignment near the surface of gastruloid cell aggregates, while the proposed coupling from these orientations to tissue mechanics remained a modelling hypothesis.

Here, we used a minimal particle-based framework to test two mechanistic hypotheses. The first was whether a transient tensile contact could create an undirected, or bipolar, mechanical memory that biases subsequent tensile contacts. This conjecture brought together experiments on early Xenopus cell aggregates [21] and the finding that local cadherin loading can redirect protrusive activity [14]. We first tested whether this rule was sufficient to generate and maintain elongation in two dimensions, including whether restricting active link initiation at the aggregate boundary altered persistence. We then tested the second hypothesis: whether locally aligned polarity could organise three-dimensional elongation by suppressing tensile contacts near its poles. To examine the roles of dimensionality and shared polarity, we compared a three-dimensional extension of link memory with a Vicsek-like parallel polarity–link model inspired by the two-dimensional de Jong formulation. Both produced only weak elongation, whereas invoking a simple Vicsek-like PCP *suppression* of links produced strong elongation across broad ranges of several tested parameters. Thus, the study identifies two minimal models of self-organised elongation and produces explicit predictions about polarity, link orientation and turnover that can be tested experimentally. Our central hypothesis is dimensional: contraction along one axis can promote elongation in 2D but favour flattening in 3D, whereas contraction across the transverse plane can promote axial elongation in 3D. Building on prescribed orthogonal link geometry [17] and self-organised elongation with two coupled polarity vectors [19], we test a minimal implementation in which one locally aligned polarity vector per cell suppresses tensile-link formation near its poles, leaving the transverse plane available for tensile contacts. This suppressive rule is biologically motivated by PCP-dependent contact inhibition of locomotion [22], without if the model reproduces the full signalling mechanism.

## Methods

### Particle-based model

The modelling hypothesis was motivated by two sets of experiments. The first was the convergent extension (elongation) of aggregates of activin-treated previously dissociated Xenopus embryonic cells [21] (Fig. 1A), i.e. gastruloid-like aggregates, that mimic axis elongation of the embryonic body. The second was experiments by Weber et al. in which pulling on single Xenopus cells by means of a cadherin-(cell adhesion protein-)-coated magnetic bead (using an electromagnet) directed protrusive activity and migration away from that pull during application of the pulling force [14] (Fig. 1B). In this setup, substrate traction counterbalances the externally applied bead force; the induced polarity subsides after force removal. We therefore tested the additional hypothesis that a transient tensile contact could leave a bipolar directional memory that biased the placement of subsequent force-bearing contacts in a bipolar manner (Fig. 1C). We refer to this cellular link behaviour as Bipolar Mechanical Reactivity (BMR).

**Fig. 1.**
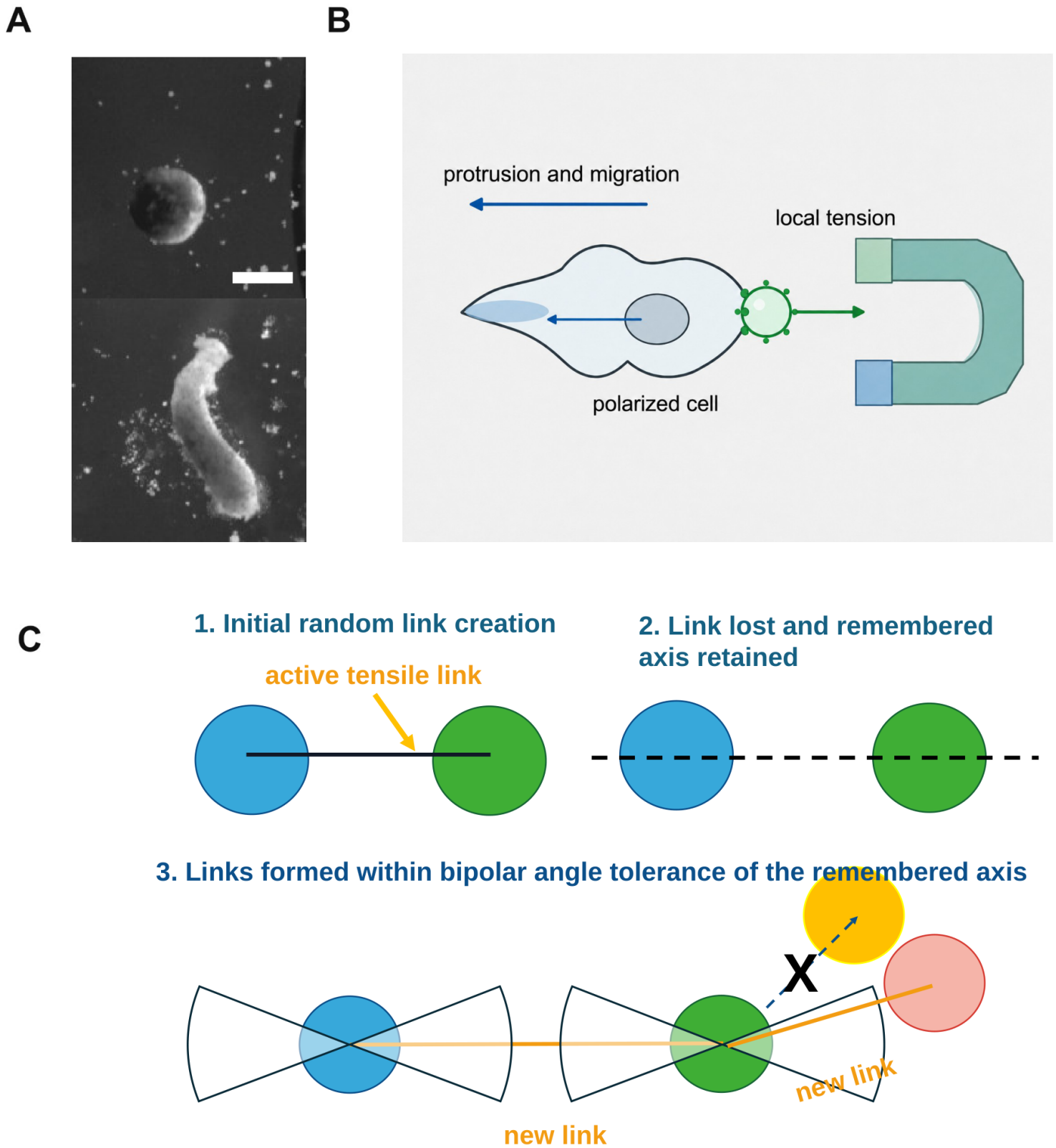
Experimental motivation, hypothesis, and 2D bipolar mechanical reactivity rule. (A) Representative experimental Xenopus embryonic cell aggregates showing a compact, approximately spheroidal aggregate before elongation (top) and an elongated aggregate after extension (bottom). Scale bar = 300 µm (B) Hypothesis schematic inspired by the cadherin-tension experiments of Weber et al. [14]. A local C-cadherin contact is established by a bead, and mechanical pulling is applied with a magnet. Local tension on cadherin can polarize the cell, such that the stressed contact defines the rear, while the main protrusion and subsequent migration are biased in the opposite direction. (C) Schematic of the 2D bipolar mechanical reactivity rule. An initial active tensile link is created between two cells. After stochastic deletion, both cells retain its undirected axis for the next feedback update. Subsequent links are then preferentially formed with eligible neighbouring cells located within the bipolar angle tolerance around either direction of the remembered axis.

Additional force, polarity-update and measurement details are provided in Supplementary Methods. In brief, we used a particle-based model framework in which particles represented cells, exerting mutual repulsion at very close range to prevent overlap, attraction at close range to represent cell-cell adhesion and transient tensile pairwise “links” to represent force-generating cell-cell protrusions of the kind experimentally observed *in vivo* in populations of intercalating cells [1, 4, 23, 24]. Link behaviour was as follows: links were removed when cell movement stretched a link beyond a defined link breakage length and at random according to a pre-defined link “kill” probability per step. In the 2D BMR model, each stochastic link deletion supplied an undirected orientation record for both formerly linked particles. If several links were deleted from one particle in the same step, their axes were retained separately and examined in shuffled order during the next feedback-link update. There was no separate cap on remembered axes beyond the number of links deleted. The records were replaced at the next stochastic-deletion step, so they were available for one feedback update, with no gradual decay. Removal at the distance cutoff did not generate an orientation record. A particle attempted to replace a lost link only when its number of active links was below a pre-defined maximum link number, and a candidate neighbour also had to remain below that limit. A new link was made with neighbouring particles that were (a) within a pre-defined maximum link-creation distance and (b) when the line joining the two particles (cell centres) lay within a pre-defined angle tolerance of either direction along the stored reference axis. Linking candidates near both the original direction and the direction 180 degrees opposite to it created the required bipolarity (Fig 1C) with the angle tolerance forming a double sector in 2D. For each stored directional record, candidates were examined in random order and at most one new link was made; both endpoint capacities were rechecked before creation.

### Centreline-based quantification of aggregate elongation

To quantify elongation in aggregates that may bend, we measured a shape centreline and local width using the same centreline-based construction in 2D and 3D (Fig. S1). In 2D, particles were grouped into equal-spatial-width bins along the analytical principal component axis; arithmetic-centroid bin centres were smoothed, and local width was the complete particle span normal to the local tangent. In 3D, the PCA axis was estimated by multi-start power iteration, after which the same equal-spatial-width binning, arithmetic-centroid bin centres and five-point smoothing were used; local width was the maximum pairwise separation of particle positions projected into the plane normal to the local tangent. Passive-boundary 2D measurements included only particles classified as interior at each recorded state. For both dimensions, one particle diameter (2r) was added to the centre-to-centre curved length and representative width before calculating the elongation ratio, which adjusts anomalous effects of extreme narrowing (e.g. gives a two-particle-wide aggregate a width of two cell diameters rather than just the 2r distance between their centres).

### Randomisation, run-level and parameter-level summaries

For the 2D and 3D particle models, the elongation ratio was recorded every 500 simulation steps. For a single run, the summary value was the largest ratio reached during that run. For each parameter condition 10 independent runs were recorded. The 2D runs covered 200,000 steps and the orthogonal 3D runs covered 50,000 steps. Randomisation affected initial link selection, stochastic link deletion and the order of feedback-link selection; in the orthogonal 3D model, initial polarity directions and the small perturbations during polarity updates were also random. Initial particle positions were fixed for a given aggregate size. Figures report the arithmetic mean and sample standard deviation of these run-level maxima.

For the 2D parameter sweeps, to provide a measure of elongation persistence, we additionally calculated the mean centreline elongation ratio for each run over the second half of the simulation (steps 100,000–200,000) and summarised these run-level means across independent runs. We also calculated the across-run mean and sample standard deviation at each recorded simulation step (Figs. S2 and S3).

To distinguish force coefficients from the forces experienced by particles, we analysed resultant link and adhesive forces separately. At each recorded step, pairwise force vectors of each type were summed for each particle, and the magnitude of each sum was averaged over particles. Averaging these particle means over the recorded steps gave the two time-mean force magnitudes; their quotient defines the link-to-adhesion force ratio. Repulsion was excluded from the adhesive component. This ratio therefore includes cancellation between differently oriented forces on a particle and differs from both the ratio of input coefficients and the mean of step-wise force ratios.

## Results

### Bipolar mechanical reactivity produces two-dimensional elongation within a bounded parameter regime

Using the reference parameterisation informed by prior models and cellular behaviours (Table 1) we found that our 2D particle-based model with Bipolar Mechanical Reactivity was capable of reliable self-organised convergent extension with a maximum contour-length/width ratio of approximately 3, demonstrating that BMR was sufficient for self-organised elongation in this two-dimensional model under the tested conditions.

**Table 1.**
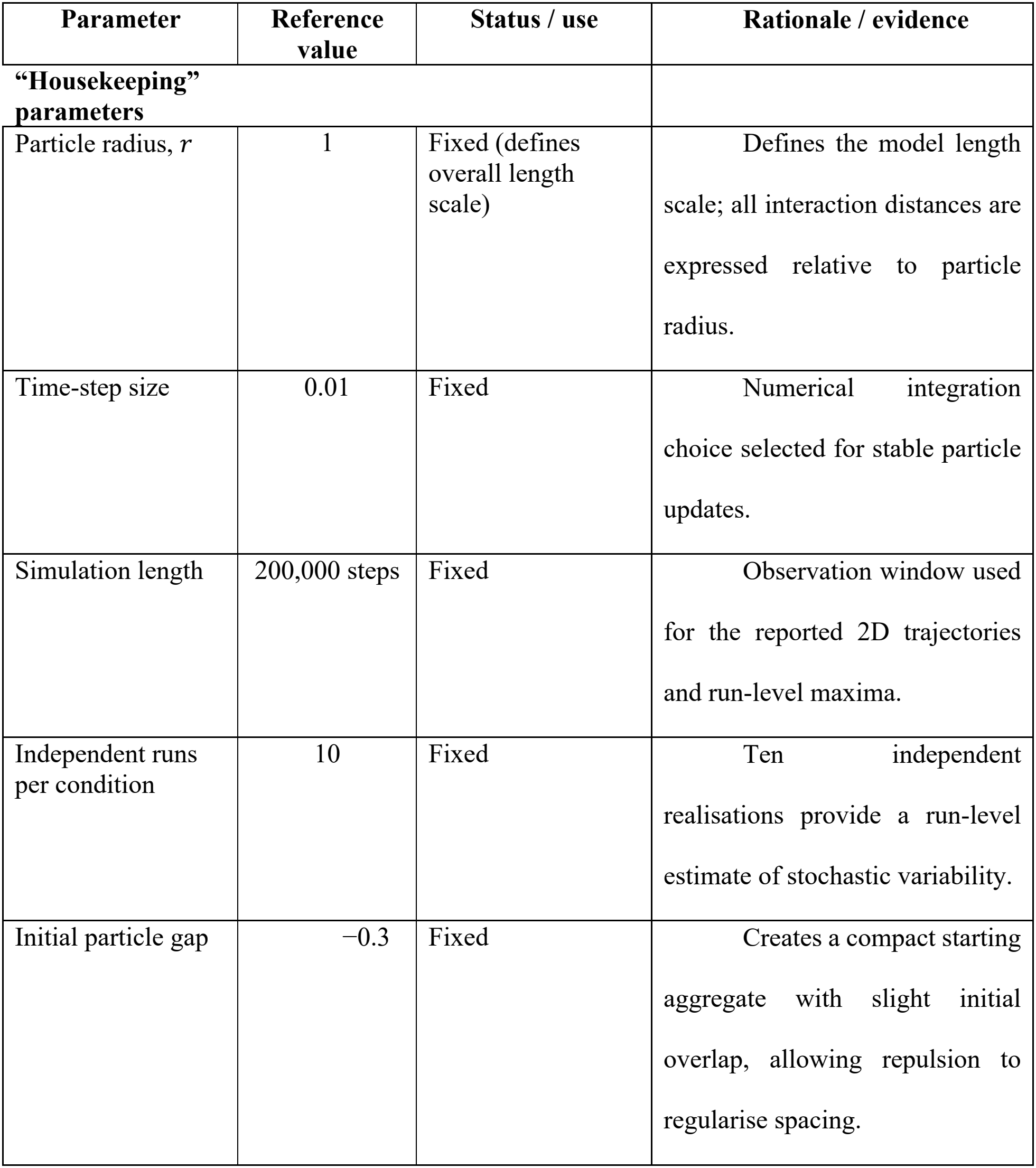
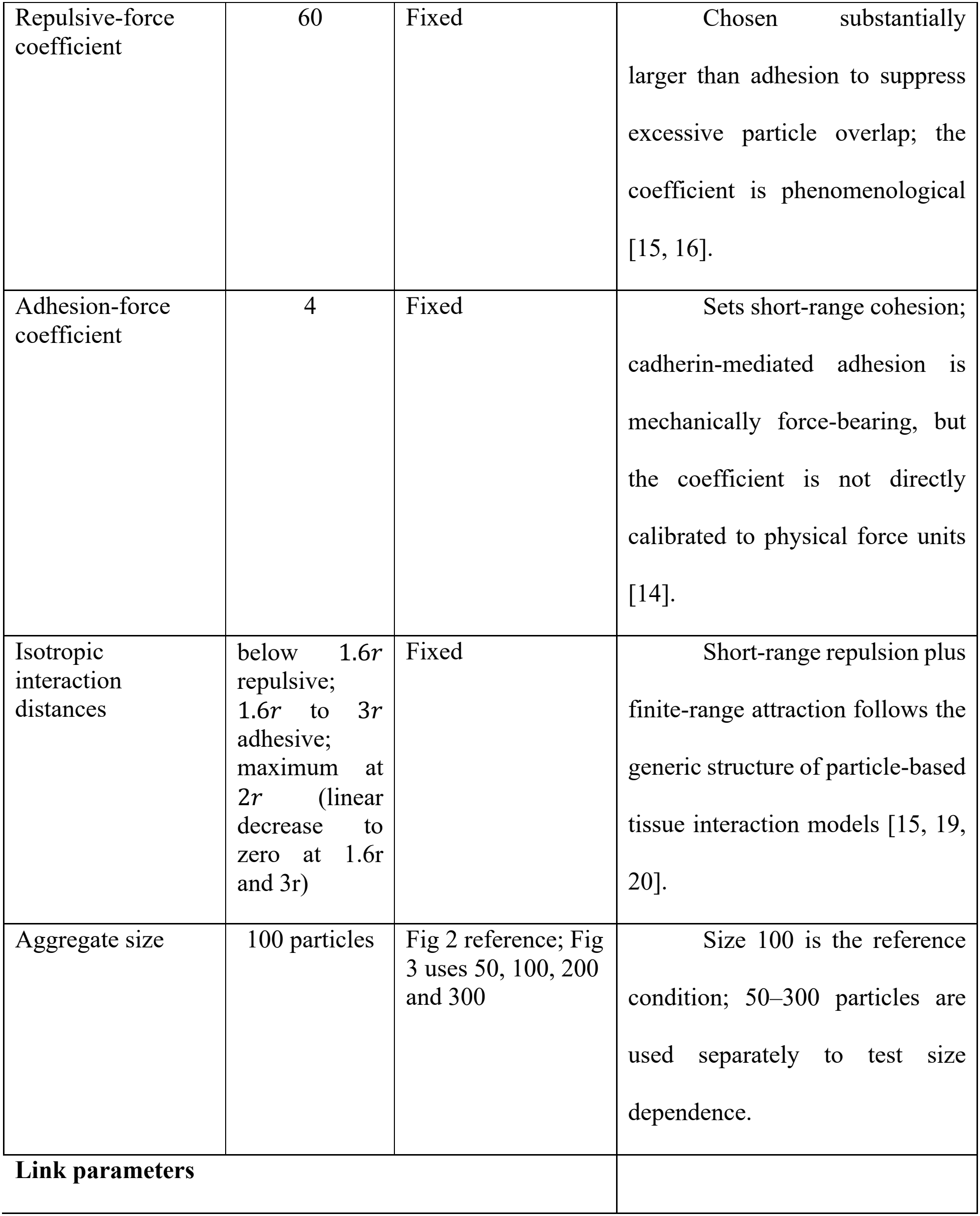
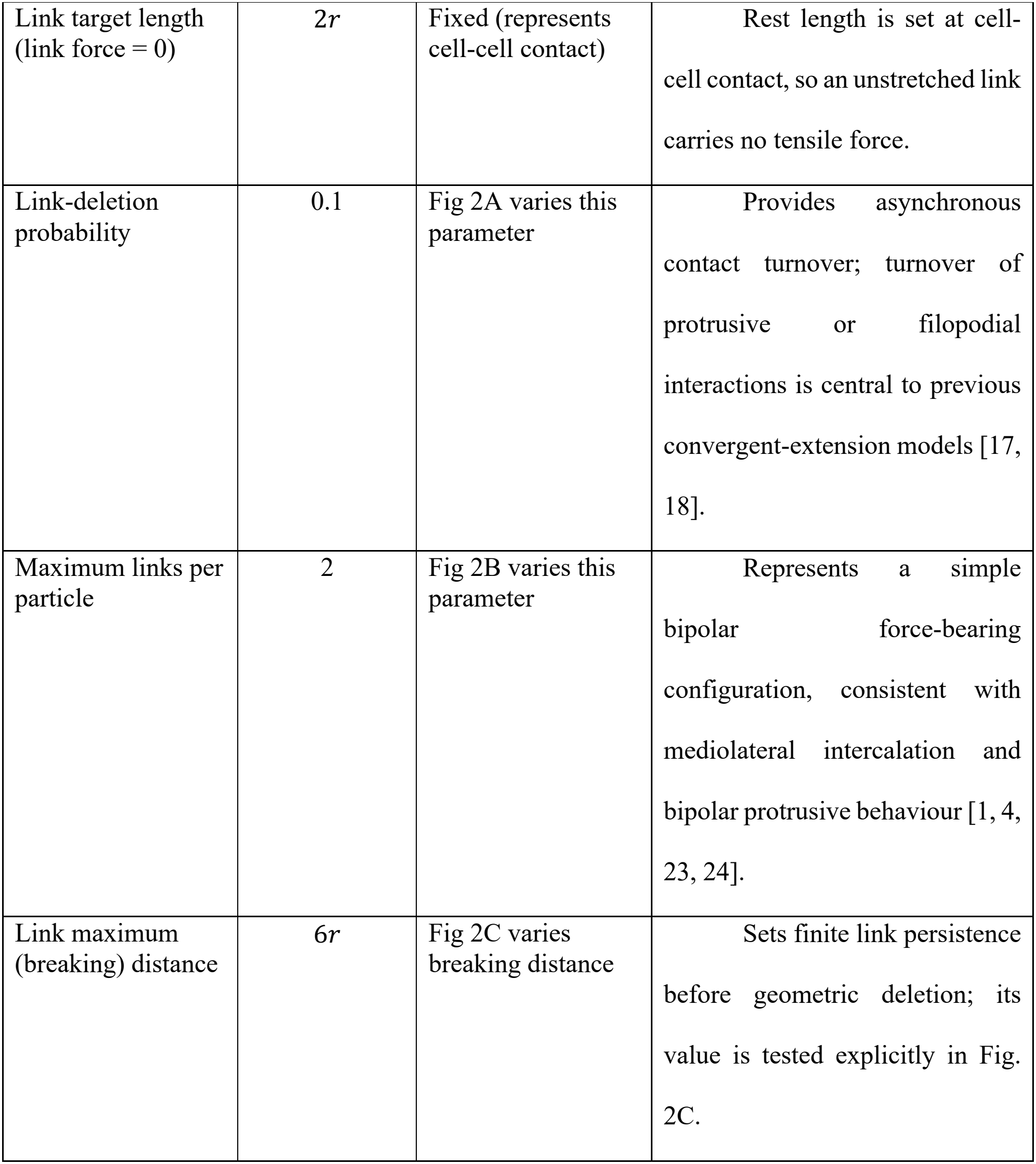
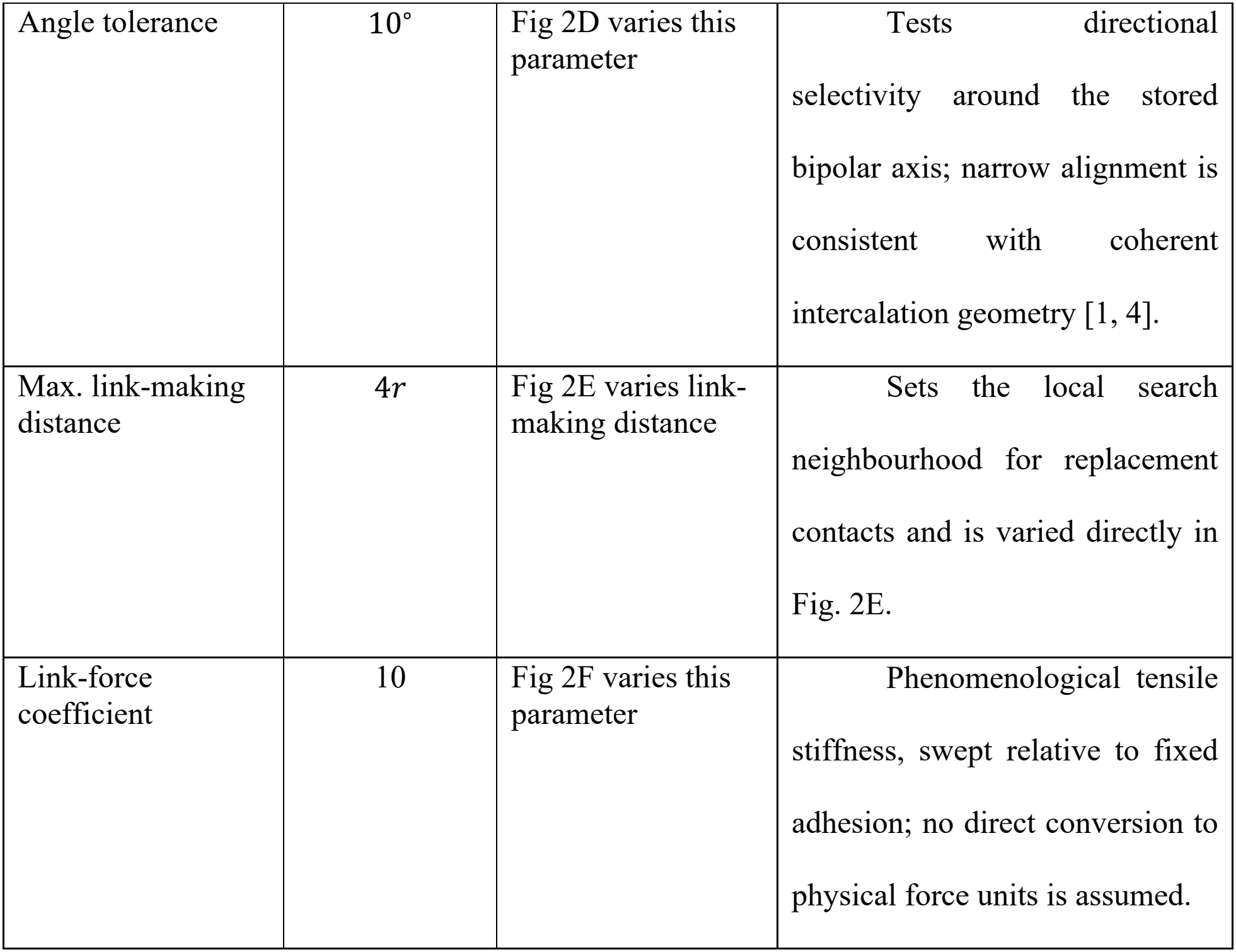
Reference parameterisation for the two-dimensional BMR simulations.

| **Parameter** | **Reference value** | **Status / use** | **Rationale / evidence** |
|---|---|---|---|
| **“Housekeeping” parameters** |  |  |  |
| Particle radius, *r* | 1 | Fixed (defines overall length scale) | Defines the model length scale; all interaction distances are expressed relative to particle radius. |
| Time-step size | 0.01 | Fixed | Numerical integration choice selected for stable particle updates. |
| Simulation length | 200,000 steps | Fixed | Observation window used for the reported 2D trajectories and run-level maxima. |
| Independent runs per condition | 10 | Fixed | Ten independent realisations provide a run-level estimate of stochastic variability. |
| Initial particle gap | −0.3 | Fixed | Creates a compact starting aggregate with slight initial overlap, allowing repulsion to regularise spacing. |
| Repulsive-force coefficient | 60 | Fixed | Chosen substantially larger than adhesion to suppress excessive particle overlap; the coefficient is phenomenological [15, 16]. |
| Adhesion-force coefficient | 4 | Fixed | Sets short-range cohesion; cadherin-mediated adhesion is mechanically force-bearing, but the coefficient is not directly calibrated to physical force units [14]. |
| Isotropic interaction distances | below 1.6*r* repulsive; 1.6*r* to 3*r* adhesive; maximum at 2*r* (linear decrease to zero at 1.6r and 3r) | Fixed | Short-range repulsion plus finite-range attraction follows the generic structure of particle-based tissue interaction models [15, 19, 20]. |
| Aggregate size | 100 particles | Fig 2 reference; Fig 3 uses 50, 100, 200 and 300 | Size 100 is the reference condition; 50–300 particles are used separately to test size dependence. |
| **Link parameters** |  |  |  |
| Link target length (link force = 0) | 2*r* | Fixed (represents cell-cell contact) | Rest length is set at cell-cell contact, so an unstretched link carries no tensile force. |
| Link-deletion probability | 0.1 | Fig 2A varies this parameter | Provides asynchronous contact turnover; turnover of protrusive or filopodial interactions is central to previous convergent-extension models [17, 18]. |
| Maximum links per particle | 2 | Fig 2B varies this parameter | Represents a simple bipolar force-bearing configuration, consistent with mediolateral intercalation and bipolar protrusive behaviour [1, 4, 23, 24]. |
| Link maximum (breaking) distance | 6*r* | Fig 2C varies breaking distance | Sets finite link persistence before geometric deletion; its value is tested explicitly in Fig. 2C. |
| Angle tolerance | 10° | Fig 2D varies this parameter | Tests directional selectivity around the stored bipolar axis; narrow alignment is consistent with coherent intercalation geometry [1, 4]. |
| Max. link-making distance | 4*r* | Fig 2E varies link-making distance | Sets the local search neighbourhood for replacement contacts and is varied directly in Fig. 2E. |
| Link-force coefficient | 10 | Fig 2F varies this parameter | Phenomenological tensile stiffness, swept relative to fixed adhesion; no direct conversion to physical force units is assumed. |

To explore the limits of this phenomenon, we varied one mechanical or geometric parameter at a time while holding the remaining parameters at the reference values in Table 1. In each Fig 2 sweep, the parameter on the horizontal axis replaced its reference value, while all other parameters retained the listed values.

**Fig 2.**
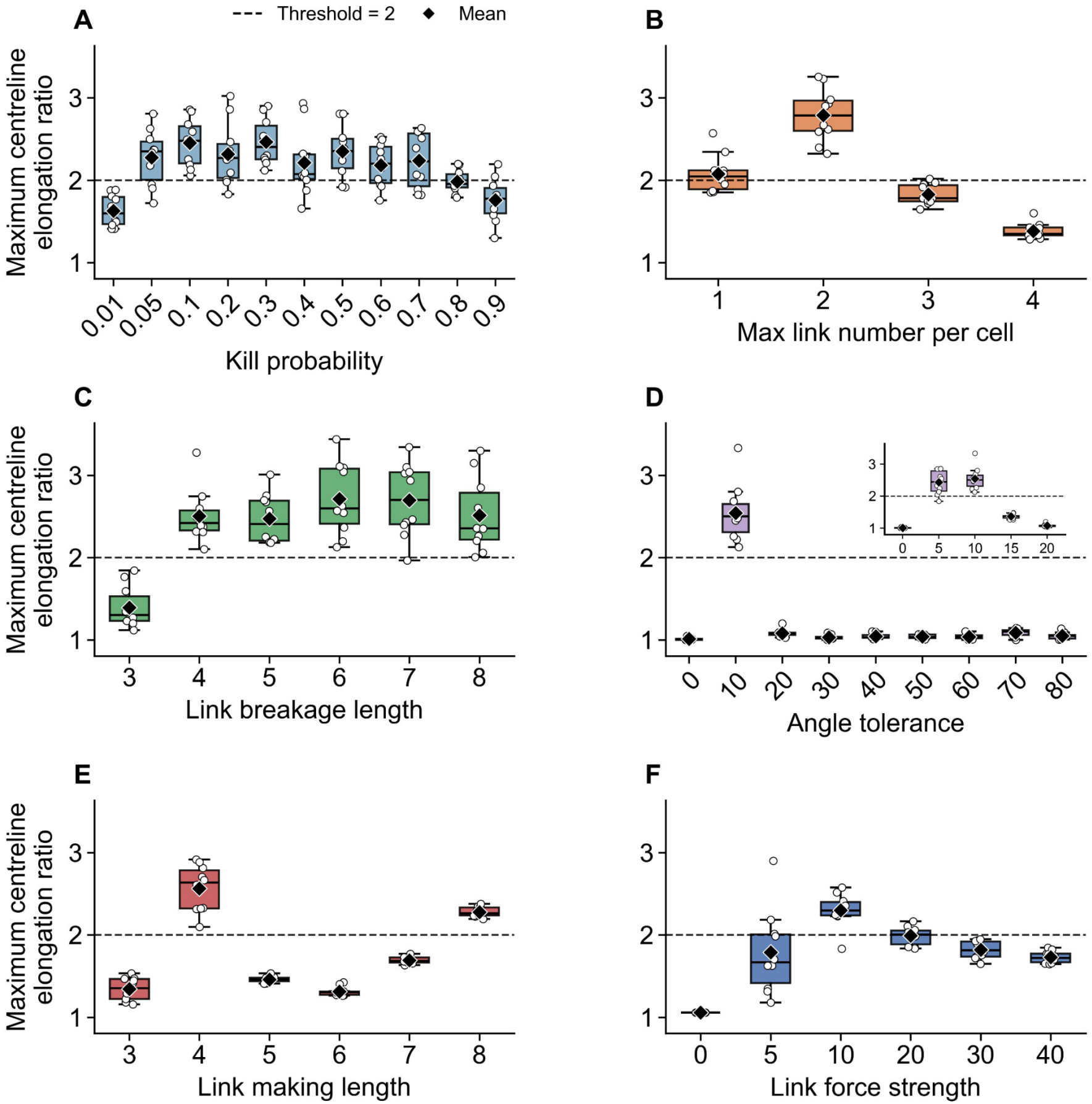
Parameter-sweep results for the 2D bipolar link model. Maximum centreline elongation ratio across parameter sweeps for (A) kill probability, (B) maximum link number per cell, (C) link breakage length, (D) angle tolerance, (E) link making length, and (F) link force strength. The inset in (D) shows the lower angle-tolerance range from 0° to 20° in greater detail. Each parameter condition includes 10 independent runs of 200,000 steps. Open circles represent individual runs, boxplots show the run-level distributions, and black diamonds indicate the arithmetic means of run-level maxima. The dashed horizontal line marks the elongation threshold of 2.

Because deleting a link both removes a force-bearing contact and creates the orientation memory used during feedback, we first varied link-deletion probability (Fig. 2A). This turnover rule differs from the periodic, synchronous filopodial refresh used by Belmonte et al. [17]; here, link deletion was asynchronous and stochastic. We observed a broad optimum between 0.1 and 0.3 (a 10–30% deletion probability per step). Considering stochastic deletion alone, these probabilities correspond to mean waiting times of approximately 3.3–10 deletion checks; conversion to simulation-time units is given in Supplementary Methods. Thus, as in the Belmonte et al. model, the shape of the optimum is consistent with a balance: contacts must persist long enough to exert force and generate movement but also turn over often enough so that links between cells in contact, and therefore at their target length and exerting no force, could be replaced.

We next asked whether greater link-making capacity would strengthen elongation (Fig 2B). A maximum of two active links per particle produced the largest elongation maxima; one link gave weaker elongation, while capacities of three or four reduced elongation. Thus, adding more simultaneous tensile link contacts did not improve elongation, despite each cell’s ability to exert more force. This suggests that excessive connectivity reduces the directional coherence of the force-bearing network. The preference for two links is qualitatively consistent with the experimentally observed bipolar protrusive behaviour of intercalating cells *in vivo* [1, 4, 23, 24] and with the more general notion that cells exert and respond to tension by aligning cytoskeletal structures along a single axis.

Varying the link-breaking distance (Fig 2C) showed that the shortest tested distance produced little elongation – links that break at very short lengths have no time to exert much traction. All distances above four cell radii supported a similar maximum elongation.

The distance over which feedback links could be made produced a bimodal response (Fig 2E). Large maxima occurred at distances of four and eight. The link-making distance sets the search range for new contacts, whereas the link-breaking distance limits their persistence. With the latter fixed at six cell radii, extending the search range beyond this value can admit contacts that initially exert no tensile force and are removed at the next length check if they remain beyond the breakage distance. Thus, a longer search range does not necessarily increase productive connectivity and this interaction may contribute to the non-monotonic response.

Directional selectivity was tested by varying the angle tolerance for feedback links (Fig 2D). An exactly zero tolerance gave no elongation because no links could be made, but narrow tolerances of approximately 5–10 degrees produced the largest elongations while broader tolerances progressively reduced elongation. In the Belmonte et al. model with a prescribed convergence axis, the best final inverse aspect ratio occurred close to the 45° value predicted from force balance [17]. That broader optimum is consistent with admitting more links that contribute a convergent force component relative to an axis fixed a priori. In our model, the requirement for self-organisation appears to impose a more stringent need for directional consistency. The directional bias is qualitatively consistent with force-induced protrusion polarisation in the bead assay [14] (Fig. 1B).

Finally, we varied the link-force coefficient (Fig 2F). This coefficient sets the tensile stiffness: at the same particle separation, a larger coefficient produces a stronger pull. For a linked pair separated by distance *d*, tensile force equalled the coefficient multiplied by extension beyond the 2*r* rest length and acted only from 2*r* to the 6*r* breakage distance. At the reference coefficient of 10, the force was therefore 10 at *d* = 3*r*, 20 at *d* = 4*r* and approached 40 immediately before breakage at *d* = 6*r*. For comparison, with the reference adhesion coefficient of 4, the non-link adhesive force reached a maximum of 1.6 model force units at a separation of 2 *r*, whereas overlap below 1.6*r* generated repulsion with coefficient 60. The largest mean of run-level maximum elongation ratios occurred at a link coefficient of 10, with lower values at the adjacent tested coefficients of 5 and 20. Thus, the sampled curve suggests a relatively narrow peak around 10, although the grid does not determine its exact width. A possible explanation is that weak links provide insufficient directional traction, whereas stronger links shorten their own extensions and reorganise the contact network, so increasing the coefficient need not increase elongation. For the analysed 100-particle 2D force record, with link and adhesion coefficients of 10 and 4, the time-mean per-particle resultant link-force magnitude was 7.9 model units and the corresponding adhesive-force magnitude was 1.2. The ratio calculated from the unrounded time-mean resultant forces was 6.4.

Those sweeps identify a restricted 2D regime in which bipolar contact renewal converts local orientation memory into aggregate elongation.

Because run-level maxima can overstate persistent elongation in fluctuating trajectories, we also examined the second-half means and time-resolved mean ± SD for the 2D parameter sweeps (Figs. S2 and S3). The broad dependencies were consistent with Fig. 2, particularly the preference for two links per cell, sufficient link persistence and narrow angular tolerance. However, the optima were not identical: the late-time mean was highest near a link-deletion probability of 0.5 rather than 0.1–0.3, link-making distance 8 was more favourable than 4, and link-force coefficients 5 and 10 gave similar late-time means. Most time-averaged ratios were lower than the run-level maxima, and several mean trajectories fluctuated or declined after initial elongation. Thus, maximum elongation describes transiently attainable states rather than their persistence.

### Passive-boundary simulations show higher recorded two-dimensional elongation ratios

Although the parameter sweeps in Fig. 2 summarised the maximum reached in each run, the time-resolved mean elongation ratio across runs was only 2–3 over a range of aggregate sizes (Fig. 3F). Thus, this basic model could reach elongated states transiently but did not maintain them consistently. Elongation increases surface area relative to volume and must therefore overcome surface-minimising tension. This suggested that mechanical organisation at the aggregate surface might determine whether an elongated state persisted. Consistent with a role for tissue boundaries, boundary conditions and intrinsic tissue polarity can organise vertebrate mesoderm [21, 25], whereas epithelial coating can reduce surface-minimising tension and permit more extensive shape change [26]. We therefore asked whether adding an outer layer of non-convergent cells would stabilise elongation in the particle model. Particles in the added boundary layer could receive links from the active interior but could not initiate links themselves. Boundary-boundary link formation was thus prevented. Boundary identity was recalculated at each step so that interior particles could enter the boundary as elongation increased perimeter length.

**Fig 3.**
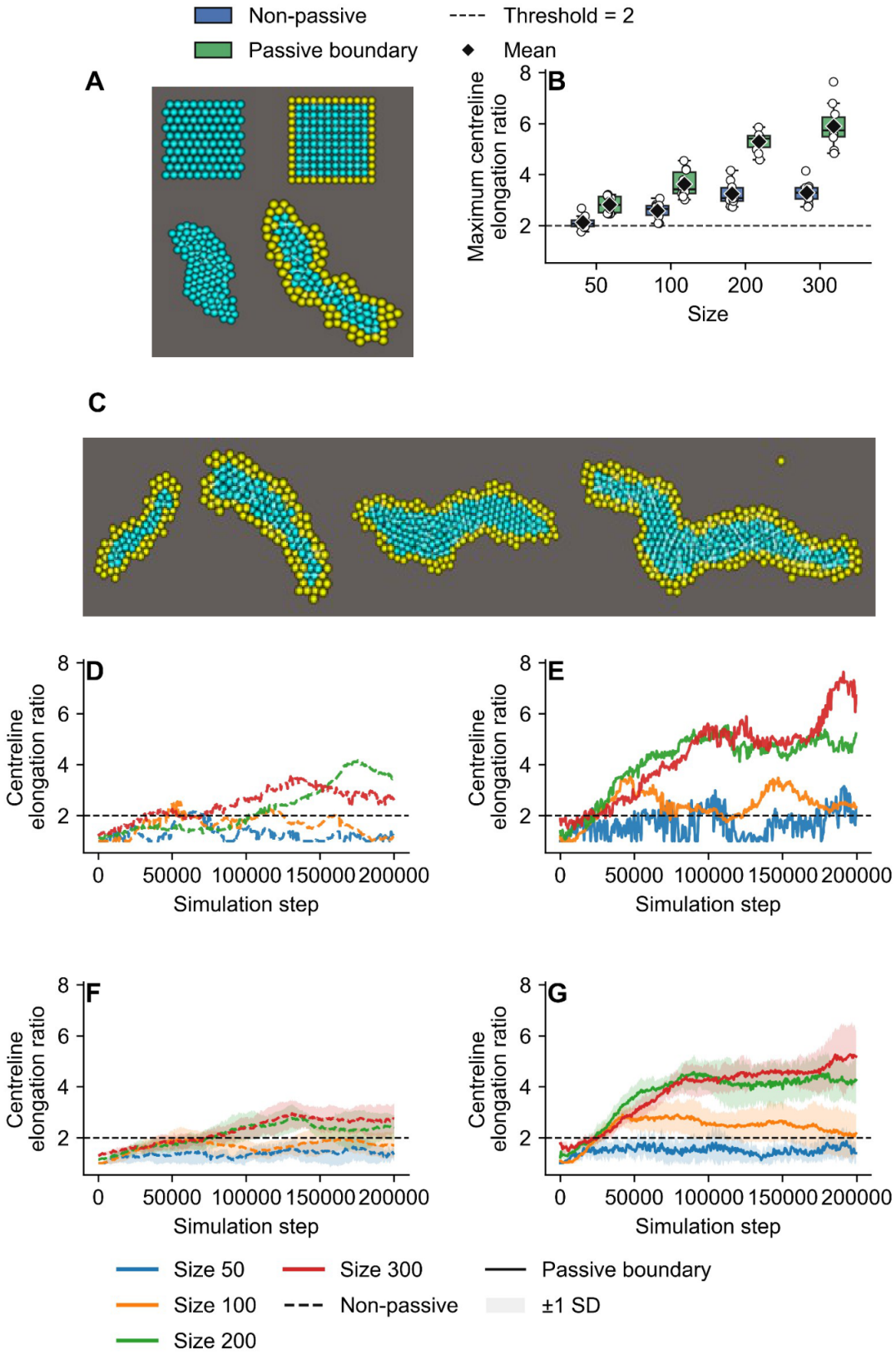
Effects of a passive outer boundary and aggregate size on 2D elongation dynamics. (A) Representative size-100 initial and final states for the non-passive and passive-boundary simulations. (B) Maximum centreline elongation ratio by aggregate size for the non-passive and passive-boundary models (sizes 50, 100, 200 and 300). Ratios use all particles in the non-passive condition and interior particles in the passive-boundary condition. Open circles represent individual simulation runs, boxplots show the distributions of run-level maxima, and black diamonds indicate the arithmetic means. (C) Representative passive-boundary aggregate configurations at the maximum centreline elongation ratio for sizes 50, 100, 200 and 300. (D–E) Representative individual centreline elongation trajectories for each aggregate size under (D) non-passive and (E) passive-boundary conditions. Dashed lines denote non-passive simulations and solid lines denote passive-boundary simulations; colours identify aggregate size. (F–G) Mean centreline elongation ratio over simulation time for (F) non-passive and (G) passive-boundary conditions. Coloured lines show the arithmetic mean trajectory across independent simulations for each aggregate size, and shaded regions indicate ±1 SD. The dashed horizontal line in (B) and (D– G) marks the elongation threshold of 2.

Representative size-100 simulations began from similarly compact states but diverged later, with the passive-boundary condition reaching greater elongation (Fig. 3A). Maximum-shape snapshots for the passive-boundary condition across the tested aggregate sizes are shown in Fig. 3C. This qualitative difference prompted a size series to test whether the boundary effect increased with particle number. Figure 3B summarises the maximum centreline ratio reached in each run. Across 10 runs per size, the separation between non-passive and passive-boundary conditions increased as the nominal aggregate-size parameter rose from 50 to 300. Run-level maxima in the non-passive condition were concentrated mainly around 2–4, whereas the passive-boundary distribution shifted progressively upward with size. These maxima are not expected to match the lower timewise mean in Fig. 3F because peaks occurred at different simulation times among runs. Within the tested range, passive-boundary simulations therefore showed a stronger size-dependent increase in recorded maxima.

Representative individual traces addressed persistence directly. Non-passive and passive-boundary traces are shown separately in Fig. 3D and Fig. 3E, respectively, so that individual trajectories remain legible. Non-passive aggregates sometimes crossed the 2:1 threshold and later relaxed, whereas passive-boundary aggregates often remained at higher ratios for longer intervals. Across-run mean trajectories show the same ordering: increasing size caused only modest changes without a passive boundary (Fig. 3F) but elevated late-time ratios when a passive boundary was present (Fig. 3G). Under the reported measurement procedure, the passive-boundary condition was associated with both larger peak ratios and longer intervals of high elongation; in the larger tested aggregates, late-time mean ratios approached approximately 5. A supplementary analysis of a relaxed link-number cap is reported in Supplementary Results (Fig. S4).

Finally, we tested whether the direction of the boundary effect was robust across modelling frameworks or specific to the particle-based framework by applying the same model structure in a lattice-based Cellular Potts model framework [27] (Fig. S5). Relative to its fully active control, the passive-boundary CPM produced more strongly deformed representative states, larger run-level maximum radii and a larger late-time mean radius across 10 runs. Because the particle and CPM analyses used different shape observables, their numerical magnitudes are not directly comparable. Nevertheless, both comparisons showed the same qualitative direction: restricting activity at the edge was associated with more persistent non-spherical deformation than the corresponding fully active condition.

### Three-dimensional extension of link memory does not produce robust elongation

Documented settings and sweep ranges are summarised in Table S1. Here, direct transfer denotes a three-dimensional link-memory extension, whose implemented directional test is specified in Supplementary Methods. Having established a productive 2D regime, we then asked whether this extension was sufficient in 3D (Fig. S6A). Representative simulations developed only limited anisotropy and remained short and round (Fig. S6B) unlike the strongly elongated 2D states. Across the one-factor parameter sweeps shown in Fig. S6C–F, the mean of the 10 run-level maxima generally remained below 2. Changing link-deletion probability altered the distributions but did not reveal a reproducibly elongating regime (Fig. S6C). Maximum link number had only small effects (Fig. S6D), and increasing breakage distance improved the response relative to the shortest condition without producing strong elongation (Fig. S6E). Narrow angle tolerances of approximately 10–15° gave the largest values in that sweep, but the response remained weak and decreased as the cone broadened (Fig. S6F).

Turnover, connectivity, link persistence and directional selectivity were each varied over broad ranges, yet none uncovered a robust elongation regime. These one-factor sweeps do not exclude elongation at untested parameter combinations or establish a uniquely geometric cause. The 3D proof of concept reported by de Jong et al. used stronger pulling than their 2D simulations [18], illustrating why numerical parameter equivalence across dimensions cannot be assumed. Nevertheless, the persistent weak response motivated a geometric hypothesis. In two dimensions, one undirected axis uniquely distinguishes directions parallel and perpendicular to it within the plane. In three dimensions, however, infinitely many planes contain the same axis. Axis memory alone therefore does not specify a unique transverse convergence direction and may permit mechanically unproductive out-of-plane linking.

### BMR plus bipolar-axis Viscek (neighbour-aligned polarity) dynamics does not produce robust axial elongation

De Jong et al. [18] reported a self-organising gastruloid model somewhat similar to the model above in that the making of new links was confined to a specified angle tolerance around a bipolar axis – a double sector (in 2D) or, in their words a “double cone” in 3D. The major difference between that model and the above model (apart from their use of the CPM framework) was the addition of a Vicsek effect [28], namely the alignment of the bipolar axis of every cell with the average of that of its immediate neighbours. Surprisingly, when we implemented this logic in our model in 3D we were unable to demonstrate axis elongation (Fig. S7). Aggregates were flattened, wedge-like or only weakly anisotropic (Fig. S7B). Varying link refresh rate, maximum link number, lnk breakage length or angle tolerance had very little effect, with the maximum “elongation” (effectively the diameter of a flattened aggregate) remaining well below 2 (Fig. S7C-F). We were subsequently kindly provided with the 3D code used by de Jong et al. (Roeland Merks, personal communication) and discovered that the geometry of the angle confinement in that code was not, in fact, a double cone (see Discussion below).

### A PCP-inspired polar exclusion rule gives strong elongation of three-dimensional aggregates

Together with the limited elongation after direct transfer from 2D to 3D, these findings suggested that additional or different constraints were required for self-organised elongation in 3D. Because links in the parallel model were aligned with the Vicsek polarity, their contraction acted along a single axis, making a flattened, oblate shape the geometric outcome. Elongation along one axis, by contrast, requires convergence along two orthogonal transverse axes. Three previous 3D models have achieved this: Belmonte et al. [17], in their Cellular Potts model, imposed an angle tolerance orthogonal to a pre-defined global orientation axis. Since we were modelling self-organisation, this could not be used as an organising principle. Ho et al. used orthogonal cell-polarity vectors whose orientation was primarily driven by proximity to the aggregate surface [19]. While this was consistent with their experimental observations of cell nuclear shape alignment with this shape constituting or indicating one such vector, the relationship between nuclear elongation and intercalation behaviour is not clear. The third model was the de Jong et al. CPM model described above that whose results we had failed to reproduce.

Inspired by these models, a principle we decided to apply was a well-known aspect of PCP biology, namely its ability to organise local polar-nematic order. Specifically, PCP proteins fall into two groups (represented by proteins Prickle and Dishevelled) that partition intracellularly (creating two poles) but bind intercellularly in adhesion complexes. We combined this Viscek-like local polarity coordination [11–13] with an additional idea. Specifically, we hypothesised that the poles exerted a suppressive effect on tensile contacts. This suppression of tensile contacts (protrusions, links) had three rationales. First, it is well known that PCP proteins are localised to the non-protrusive anterior and posterior faces of cells undergoing convergent extension [12]. Second, this protrusion-suppression provides a simple solution to the problem of organising orthogonality: polarity should identify the directions in which tensile links are excluded so that force-bearing contacts should form in the approximately orthogonal plane. Third, it is quite independently known that contact inhibition of locomotion in Xenopus neural crest cells, where contact triggers protrusion collapse and repolarisation, requires PCP function [29]. This CIL-associated PCP function has not previously been linked to PCP function during convergent extension.

To test this hypothesis, we assigned each cell a PCP-inspired polarity vector, retained Vicsek-type local neighbour alignment, and changed how this polarity constrained tensile contacts (Fig 4A, left). Candidate tensile links were admitted only when their directions lay close to the plane perpendicular to the individual cell’s polarity vector, thereby excluding both polar caps (Fig 4A, right). The polarity update used two sequential operations. First, the mean polarity of nearby cells supplied a target direction. Second, when the active links defined a mean axis, the part of the target pointing along that axis was removed. The remaining target therefore lay in the plane perpendicular to the link axis; when no link axis was defined, the neighbour-derived target was used directly. Neighbours thus supplied a preferred direction, and existing links constrained that direction. These were not two independently weighted contributions. Polarity therefore specified a local axial frame, whereas force-bearing contacts were organised in the transverse plane. The shared reference settings for this analysis are listed in Table 2. Within the permitted band, candidate selection also favoured alignment with existing links, with deleted-link directions providing a fallback when an active-link axis was unavailable.

**Fig 4.**
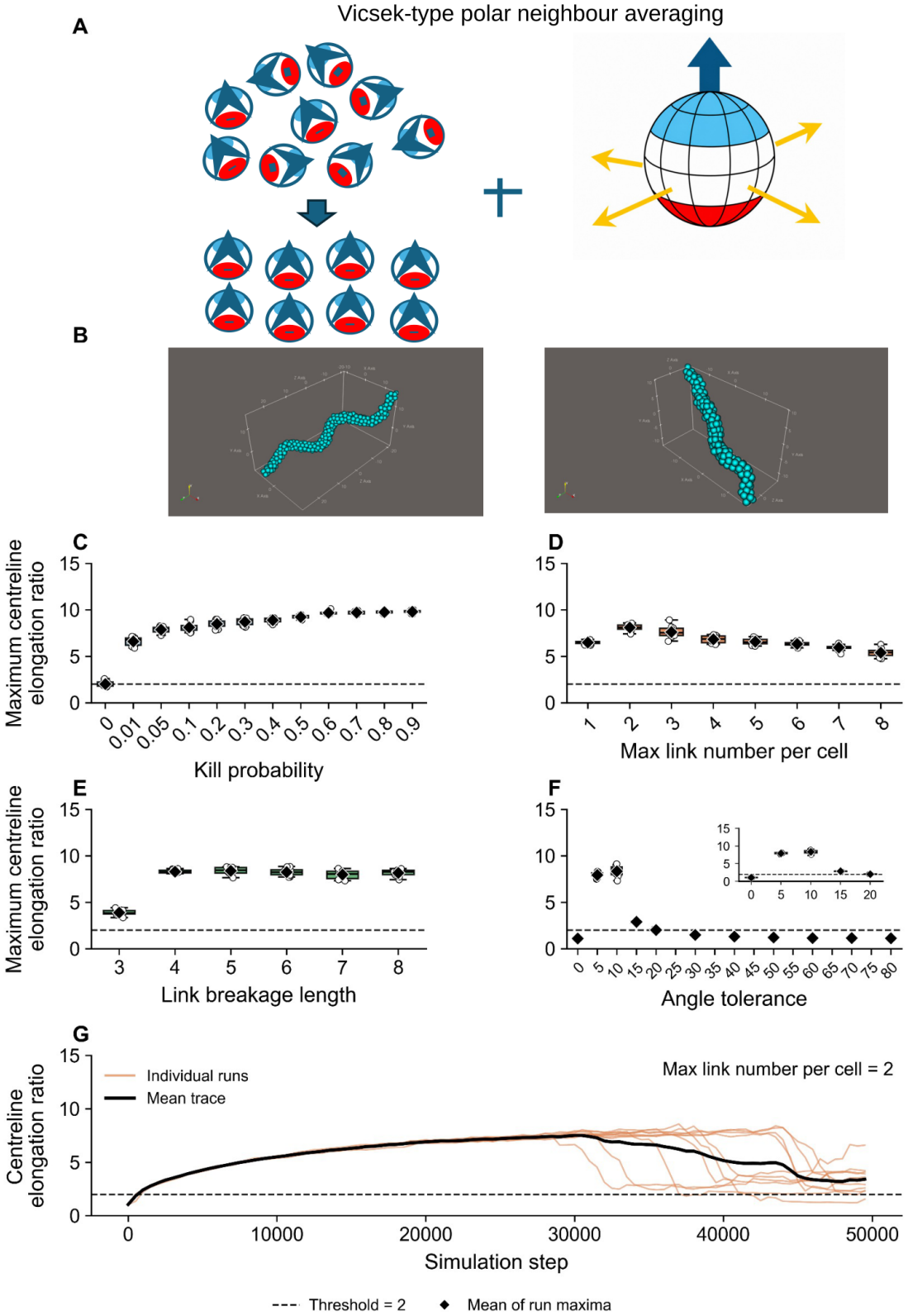
Perpendicular-to-polarity link alignment and pole-excluded 3D elongation. (A) Schematic of the 3D mechanism. Vicsek-type polar neighbour averaging supplied a target direction for each particle. New tensile links were preferentially formed close to the plane perpendicular to each particle’s polarity, excluding both polar regions. When active links defined a mean axis, the target was projected perpendicular to that axis before the gradual polarity update. (B) Representative final 3D simulation states showing elongated and curved aggregates generated by this mechanism. (C–F) Maximum centreline elongation ratio across parameter sweeps for (C) kill probability, (D) maximum link number per cell, (E) link breakage length and (F) angle tolerance. The inset in (F) shows the lower angle-tolerance range from 0° to 20° in greater detail. (G) Time-resolved centreline elongation ratio over 50,000 steps for the 10 independent simulations at a maximum of two links per cell, corresponding to (D). Thin coloured lines show individual simulation trajectories and the black line shows their arithmetic mean at each recorded step. Each parameter condition included 10 independent simulation runs. Open circles represent individual runs, boxplots show the run-level distributions and black diamonds indicate the arithmetic means of run-level maxima. The dashed horizontal line marks the elongation threshold of 2.

**Table 2.** Reference parameterisation for the orthogonal three-dimensional polarity–link model analysed in **Fig. 4.Supporting Information Captions**

| **Parameter** | **Reference value** | **Status / use** |
|---|---|---|
| **“Housekeeping” parameters** |  |  |
| Particle radius, *r* | 1 | Fixed length scale |
| Simulation length | 50,000 steps | Observation window for the orthogonal 3D analysis; Fig. 4G |
| Recording interval | 500 steps | Elongation measured at this interval |
| Particle number in force analysis | 300 | Applies to the analysed 3D force record |
| Independent runs per condition | 10 | Fixed |
| Repulsive-force coefficient | 60 | Fixed |
| Adhesion-force coefficient | 10 | Fixed |
| **Link parameters** |  |  |
| Initial link-search distance | 4*r* | Fixed |
| Link rest length | 2*r* | Fixed |
| Link-force coefficient | 30 | Reference setting in Fig 4 |
| Maximum linked / breakage distance | 6*r* | Fig 4E varies this parameter |
| Maximum active links per particle | 2 | Fig 4D varies this parameter |
| Link-deletion probability | 0.1 | Fig 4C varies this parameter |
| Angle tolerance | 10° | Fig 4F varies this parameter |
| Polarity relaxation rate, *α* | 0.12 | Fixed |
| Polarity alignment radius | 4*r* | Fixed |
| Polarity noise magnitude | 0.02 | Fixed |

The polarity-update settings were fixed throughout the Fig. 4 sweeps (Table 2; Supplementary Methods).

The PCP-inspired orthogonal-coupling model produced strongly elongated aggregates with varying degrees of curvature (Fig. 4B). These morphologies were distinct from both the short, thick aggregates produced by the direct-transfer model and the weakly anisotropic aggregates produced by the parallel-coupling model.

In the analysed 300-particle orthogonal 3D force record, the time-mean per-particle resultant link-force magnitude was 49 model units and the corresponding adhesive-force magnitude was 9.9, giving a link-to-adhesion force ratio of 4.9. This is comparable to the sixfold ratio between the 120 pN force exerted by the lamellipodial stress-fibre approximation of colliding Drosophila hemocytes and the 20 pN at their free substrate-adherent cell edges [30].

We first tested whether link turnover remained important (Fig. 4C). In the absence of stochastic link deletion, the mean maximum centreline elongation ratio was approximately 2, whereas introducing a deletion probability of 0.01 increased it to approximately 6.5. Increasing the deletion probability further produced a gradual rise in elongation, with mean maxima approaching 9–10 at probabilities between 0.5 and 0.9. No decline in elongation was observed across the expanded parameter range. Thus, repeated link renewal promoted aggregate elongation even when link formation was geometrically restricted to the plane perpendicular to polarity. The high run-level maxima at large deletion probabilities suggest that repeated short-lived tensile interactions may be sufficient to produce transient collective deformation, without establishing sustained tension.

We next varied the maximum permitted number of active links per particle from 1 to 8 (Fig. 4D). Figure 4D reports the maximum centreline elongation ratio reached in each run. Again, the PCP-inclusive self-organisation model provided strong elongation over a broad range of link number maxima with the highest observed mean at a maximum link number of 2. To distinguish these run-level maxima from time-resolved behaviour, Fig. 4G shows the 10 individual trajectories at the two-link condition and their arithmetic mean at each recorded step. The trajectories initially increased, but several subsequently dropped sharply. These late decreases preclude treating the entire recording window as a common steady state; fragmentation was observed in highly elongated simulated aggregates.

Link-breaking distance showed an approximately threshold-like response (Fig 4E). The shortest tested value, 3*r*, supported only modest elongation, whereas values above 4*r* produced similar higher mean maxima.

Finally, angle tolerance was the most sharply constrained parameter (Fig 4F). Narrow tolerances of approximately 5-10 degrees produced the largest centreline ratios; the response fell substantially by 15-20 degrees and approached the low-anisotropy range at broader tolerances. Presumably, because widening the tolerance admits link directions farther from the plane perpendicular to polarity, high elongation within the tested settings required precise orthogonal polarity-to-link coupling.

Thus, local alignment of cellular polarity, as is well established for PCP, together with a simple protrusion-suppressive function associated with PCP-dependent CIL, is sufficient to generate axial aggregate elongation in this particle model. Strong elongation is also observed in notochord-containing trunk organoids [31], although their reported lengths are not directly comparable to our centreline ratios. The model supported strong elongation across several parameter ranges, but its sensitivity to angular tolerance limits claims robustness. Finally, although previous Potts models have been extremely important in the development of ideas around convergent extension, representing each cell by a single particle makes repeated parameter exploration practical.

## Discussion

The study identifies two distinct models: a 2D BMR model based on transient tensile contact history and a 3D PCP-CIL model based on polar suppression of tensile contacts. In the former, bipolar renewal of tensile links generated elongation when in two-dimensions but failed to do so in 3D (at least within the biologically reasonable parameter space tested). This was not remedied by addition of Vicsek dynamics (local neighbour alignment) to the BMR model, despite the report by de Jong et al. that a very similar model did indeed elongate [18]. However, by considering the CIL function of PCP we arrived at a model in which the poles excluded tensile contacts. This achieved efficient and extensive CE, albeit within a fairly narrow angle tolerance parameter range.

Thanks to the sharing of the unpublished 3D code with us by Prof. R. Merks, we were able to determine that de Jong et al.’s 3D model did not use a double-cone angle confinement but rather a double-cone angle exclusion. This had the effect, similar to the “rotation around the polarization vector” of Belmonte et al. [17] and to the model we arrived at via the CIL principle. Likely, this arose because conversion of the 2D model angle restriction to 3D can be done in two ways (also pointed out by Belmonte et al. [17]), namely sweeping the 2D double sector around the sectors’ common radius to make a double cone or sweeping the the 2D double sector around a line perpendicular to that axis, creating an equatorial restriction equivalent to a polar exclusion.

Thus, our results combined with the abovementioned models, arrive at what is, in effect, a consensus model rooted in the known molecular cell biology of PCP, CIL and convergent extension itself. The link between the CE and CIL functions of PCP does not appear to have been made hitherto [32] (R. Mayor, UCL, personal communication).

We do not wish to suggest that other mechanisms are not involved in gastruloid CE. On the contrary, there are at least three reasons for thinking the opposite. First, there is the principle of “double assurance”, the idea named by Spemann [33] that developmental processes have two (or more) redundant mechanisms so that they are robust to noise and perturbation. Thus, despite being less potent, the BMR mechanism could contribute to CE (especially since CE is sometimes an effectively 2D process [29]). Second, it is recently experimentally established that initial symmetry-breaking in mammalian gastruloids is achieved through initial bistable differentiation into two (“salt-and-pepper”) intermingled cell types that subsequent cell self-sort into two side-by-side near-spheres [34, 35]. This is compatible with our model, as a prior step, and could provide an initial directional bias through local cell-cell interactions at the interface between the domains. Third, asymmetries of gene expression, including of cell-cell adhesion and morphogen signalling genes, are also evident in gastruloids [34, 35]. These likely also contribute to directing polarised cell movements. The latter two mechanisms highlight a limitation of our model, namely that the axis generated is not polar – its ends are indistinguishable.

The narrow angular optimum of the PCP-CIL model suggests that this mechanism alone is sensitive to directional errors. It is possible that PCP does achieve extremely high alignment, but it is also possible that other mechanisms could widen this optimum. One possibility is the adaptation of cell shape to surrounding forces: in Xenopus CE, initially randomly-oriented protrusions are succeeded by bipolar protrusions and then cell shape elongation in the direction of the protrusions [36], although it should be noted that the extreme aspect ratios presented in many primary and review articles are characteristic of explants immobilised on highly adherent fibronectin (which elongate because unable to rearrange); aspect ratios in vivo are much lower [37].

The one-particle-per-cell representation makes further parameter exploration practical as it is less computationally costly than many Cellular Potts Model implementations (although recent CPMs are now highly efficient). For example, introducing differential adhesion between two cell types with PCP-CIL behaviours would test how cell sorting interacts with tensile link coupling, building on earlier sorting and gastruloid models [18, 27]. More importantly, however, is that the PCP-CIL design works in both CPM and particle-based frameworks. This minimal model thus sets an agenda for further analysis for the important processes of axis formation and developmental self-organisation.

S1 Fig. Centreline-based elongation metric for 2D and 3D particle aggregates. Particle centres were projected onto the principal component analysis (PCA) axis and divided into equal-spatial-width bins; bins containing fewer than four particles were excluded. Bin centroids were smoothed using a five-point moving average to construct the curved centreline (blue), with local tangents calculated from adjacent points. (A) In two dimensions, local width was the full particle-centre span projected along the normal to the local tangent (green arrows). (B) In three dimensions, local width was the maximum pairwise separation of particle centres projected onto the plane perpendicular to the local tangent (green segments). The curved length was the sum of consecutive centreline-segment lengths, while representative width was the mean of valid local widths, including zero-width cross-sections. One particle diameter was added to both measurements when calculating the corrected elongation ratio.

Supplementary Fig. S2. Second-half mean centreline elongation ratios in the 2D BMR model. Mean elongation ratios over simulation steps 100,000–200,000 for parameter sweeps of (A) kill probability, (B) maximum link number per cell, (C) link breakage length, (D) angle tolerance, (E) link-making length and (F) link-force strength. The inset in (D) highlights angle tolerances of 0°–20°. Each condition includes 10 independent simulations. Open circles represent individual run means, boxplots show their distributions, and black diamonds indicate the arithmetic means. The dashed horizontal line marks the elongation threshold of 2.

Supplementary Fig. S3. Time-resolved centreline elongation in the 2D BMR model. Mean elongation trajectories across 10 independent simulations for parameter sweeps of (A) kill probability, (B) maximum link number per cell, (C) link breakage length, (D) angle tolerance, (E) link-making length and (F) link-force strength. Coloured lines indicate different parameter values, and shaded regions represent ±1 SD across runs. The vertical dotted line marks the start of the second-half averaging window at step 100,000, while the horizontal dashed line indicates the elongation threshold of 2.

Supplementary Fig. S4. Temporary over-cap link creation and a passive boundary jointly enhance size-dependent elongation. The temporary over-cap link-creation variant checks the nominal maximum link number only before an eligible particle enters the feedback-link creation loop. A particle that begins an update below the maximum can therefore create multiple links during that update and temporarily finish above the nominal link cap. (A–D) Maximum centreline elongation ratio for aggregates of size (A) 50, (B) 100, (C) 200 and (D) 300 under four conditions: non-passive, passive boundary, non-passive temporary over-cap, and passive-boundary temporary over-cap. Open circles represent individual simulation runs, boxplots show the distributions of run-level maxima, and black diamonds indicate the arithmetic means. The dashed horizontal line marks the elongation threshold of 2. (E) Time-resolved distribution of active-link number for inner particles in the size-200 passive-boundary simulations under the strict capacity-limited and temporary over-cap (leaky) rules. Curves show the mean fraction of inner particles carrying 0, 1, 2, 3, 4 or ≥5 active links across 10 independent simulations; shaded regions indicate ±1 SD. (F) Local link-order score as a function of the number of active links immediately after feedback for the same strict capacity-limited and temporary over-cap simulations. Each open circle represents the mean local link-order score from one independent simulation for the indicated link-number class; boxplots show the run-level distributions and black diamonds indicate their arithmetic means.

Supplementary Fig. S5. Passive-boundary effects on aggregate deformation in the Cellular Potts model (CPM). (A) Representative initial and final simulation states for the non-passive and passive-boundary CPM conditions. The upper row shows the compact initial aggregates, and the lower row shows the corresponding final states after 100,000 simulation steps; the non-passive condition is shown on the left and the passive-boundary condition on the right. (B) Maximum recorded radius for the non-passive and passive-boundary conditions across 10 independent simulation runs. Open circles represent individual runs, boxplots show the run-level distributions, and black diamonds indicate the arithmetic means. (C) Mean largest-radius trajectories over 100,000 simulation steps. Solid lines show the mean trajectories, and shaded regions indicate ±1 SD across runs.

Supplementary Fig. S6. Direct transfer of the 2D mechanism to a 3D model. (A) Schematic of the 3D bipolar rule for link mechanical reactivity. After link loss, new links are preferentially formed within the angle tolerance defined around the remembered link axis. (B) Representative initial and final 3D aggregate states. (C–F) Maximum centreline elongation ratio from 3D parameter sweeps for (C) kill probability, (D) maximum link number per cell, (E) link breakage length, and (F) angle tolerance. Each parameter condition includes 10 simulation runs. Table S1 lists the documented settings and sweep ranges. Open circles represent individual runs, boxplots show the run-level distributions, and black diamonds indicate the means. The dashed horizontal line marks the elongation threshold of 2.

Supplementary Fig. S7. Parallel-to-polarity link alignment rule and 3D parameter-sweep results. (A) Schematic of the parallel-to-polarity mechanism. Local neighbour averaging is first used to estimate the local mean polar direction, and newly formed links are then preferentially aligned parallel to the local polarity direction. (B) Representative size-300 aggregates: an initial configuration followed by final states at angle tolerances of 15°, 30° and 45° (left to right). (C–F) Parameter-sweep results for the maximum centreline elongation ratio, for (C) link refresh interval, (D) maximum link number per cell, (E) link breakage length, and (F) angle tolerance. Each parameter condition includes 10 simulation runs. Open circles represent individual runs, boxplots show the run-level distributions, and black diamonds indicate the means. The dashed horizontal line marks the elongation threshold of 2.

