## Supplementary figures and images for "Mechanical memory and locally-aligned polar suppression generate self-organised aggregate elongation"

### Fig.S1

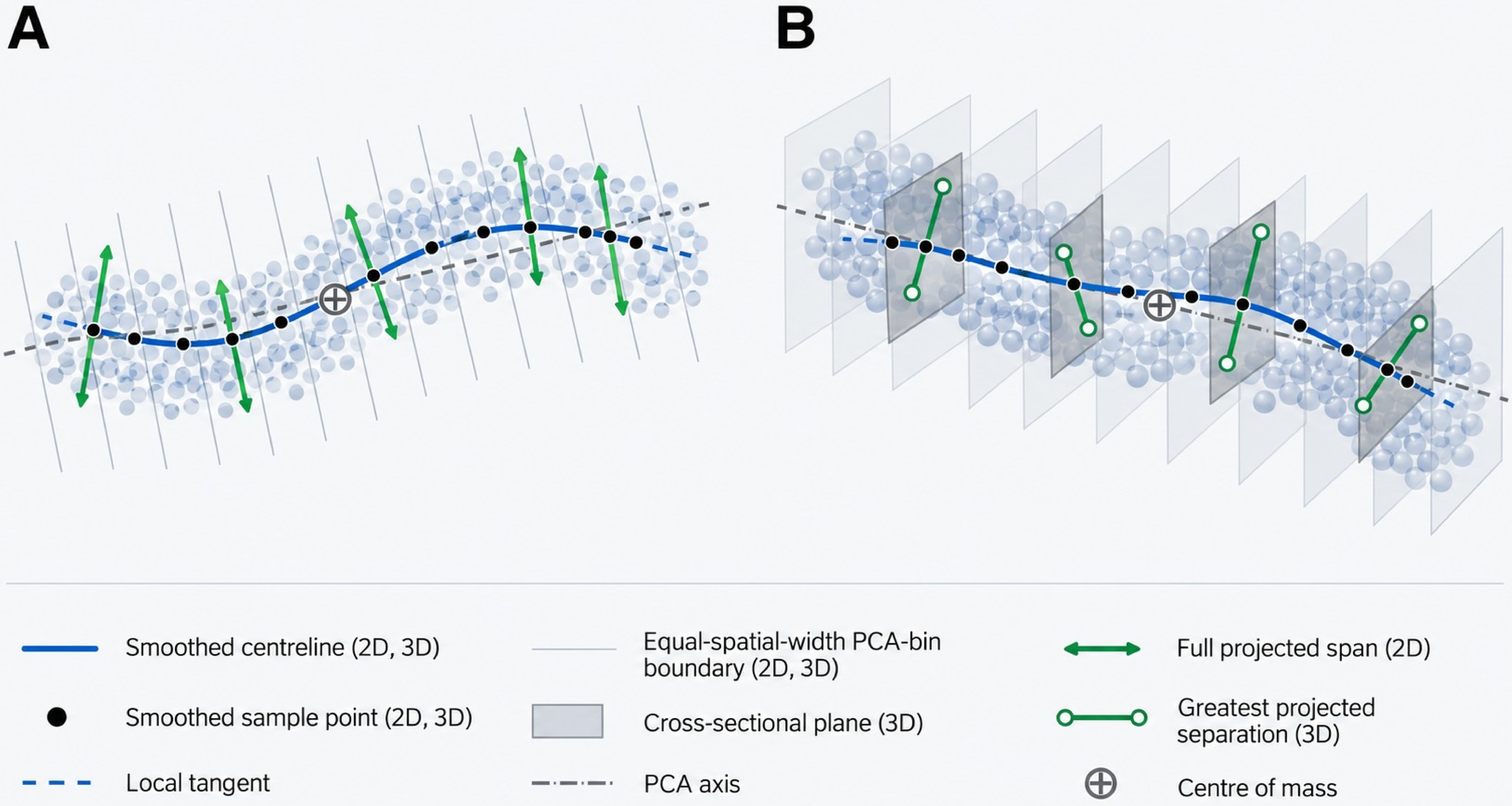

A
B
Smoothed centreline (2D, 3D)
Smoothed sample point (2D, 3D)
Local tangent
Equal-spatial-width PCA-bin boundary (2D, 3D)
Cross-sectional plane (3D)
PCA axis
Full projected span (2D)
Greatest projected separation (3D)
Centre of mass

### Fig.S2

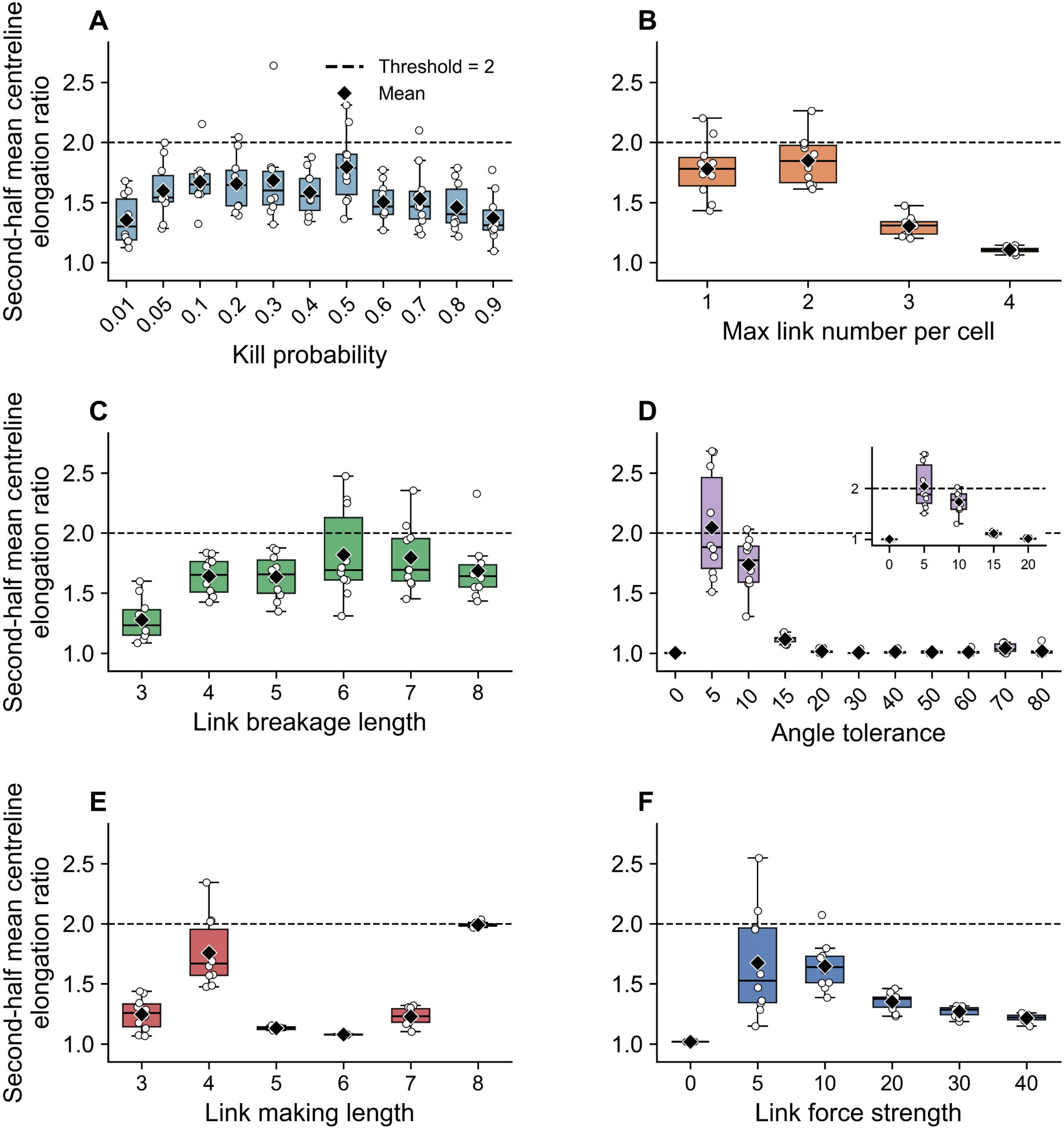

A
Second-half mean centreline elongation ratio
2.5
2.0
1.5
1.0
Threshold = 2
Mean
0.01
0.05
0.1
0.2
0.3
0.4
0.5
0.6
0.7
0.8
0.9
Kill probability
B
2.5
2.0
1.5
1.0
1
2
3
4
Max link number per cell
C
Second-half mean centreline elongation ratio
2.5
2.0
1.5
1.0
3
4
5
6
7
8
Link breakage length
D
2.5
2.0
1.5
1.0
0
5
10
15
20
30
40
50
60
70
80
Angle tolerance
2
1
0
5
10
15
20
E
Second-half mean centreline elongation ratio
2.5
2.0
1.5
1.0
3
4
5
6
7
8
Link making length
F
2.5
2.0
1.5
1.0
0
5
10
20
30
40
Link force strength

### Fig.S3

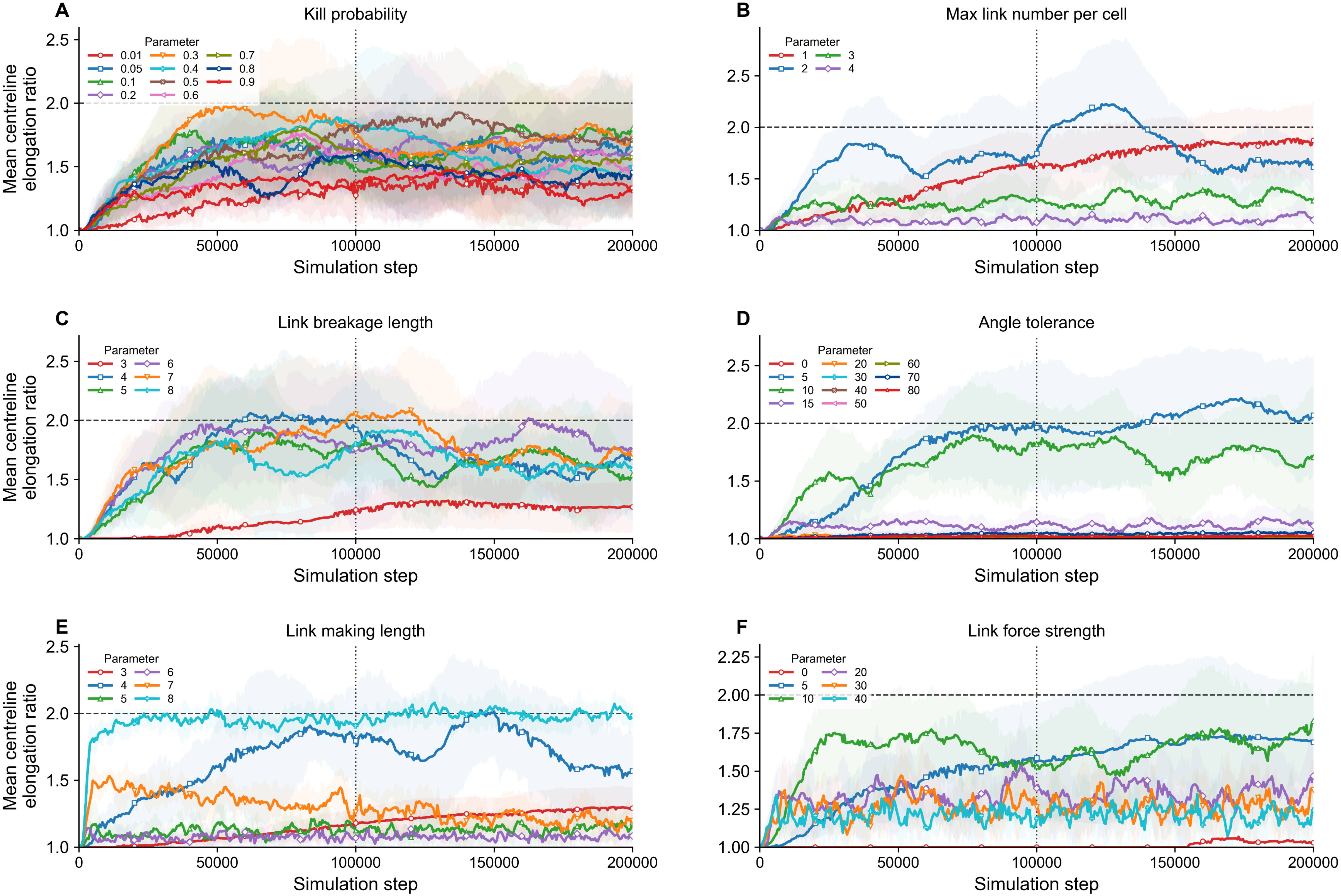

A
Kill probability
Mean centreline elongation ratio
2.5
2.0
1.5
1.0
0
50000
100000
150000
200000
Simulation step
Parameter
0.01
0.05
0.1
0.2
0.3
0.4
0.5
0.6
0.7
0.8
0.9

B
Max link number per cell
2.5
2.0
1.5
1.0
0
50000
100000
150000
200000
Simulation step
Parameter
1
2
3
4

C
Link breakage length
Mean centreline elongation ratio
2.5
2.0
1.5
1.0
0
50000
100000
150000
200000
Simulation step
Parameter
3
4
5
6
7
8

D
Angle tolerance
2.5
2.0
1.5
1.0
0
50000
100000
150000
200000
Simulation step
Parameter
0
5
10
15
20
30
40
50
60
70
80

E
Link making length
Mean centreline elongation ratio
2.5
2.0
1.5
1.0
0
50000
100000
150000
200000
Simulation step
Parameter
3
4
5
6
7
8

F
Link force strength
2.25
2.00
1.75
1.50
1.25
1.00
0
50000
100000
150000
200000
Simulation step
Parameter
0
5
10
20
30
40

### Fig.S4

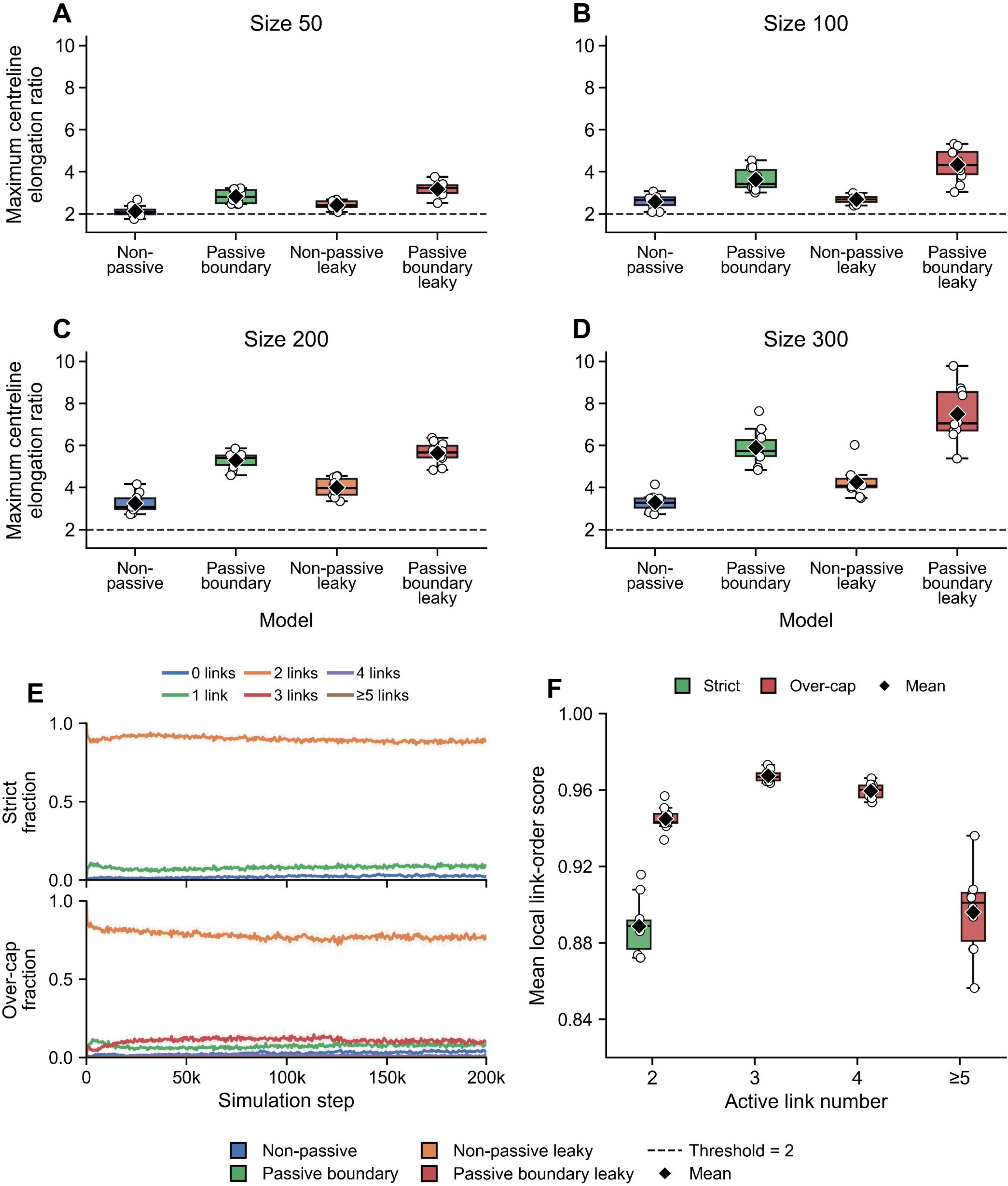

A
Size 50
Maximum centreline elongation ratio
10
8
6
4
2
Non-passive
Passive boundary
Non-passive leaky
Passive boundary leaky
B
Size 100
10
8
6
4
2
Non-passive
Passive boundary
Non-passive leaky
Passive boundary leaky
C
Size 200
Maximum centreline elongation ratio
10
8
6
4
2
Non-passive
Passive boundary
Non-passive leaky
Passive boundary leaky
Model
D
Size 300
10
8
6
4
2
Non-passive
Passive boundary
Non-passive leaky
Passive boundary leaky
Model
E
0 links
1 link
2 links
3 links
4 links
≥5 links
Strict fraction
1.0
0.5
0.0
Over-cap fraction
1.0
0.5
0.0
0
50k
100k
150k
200k
Simulation step
F
Strict
Over-cap
Mean
Mean local link-order score
1.00
0.96
0.92
0.88
0.84
2
3
4
≥5
Active link number
Non-passive
Passive boundary
Non-passive leaky
Passive boundary leaky
Threshold = 2
Mean

### Fig.S5

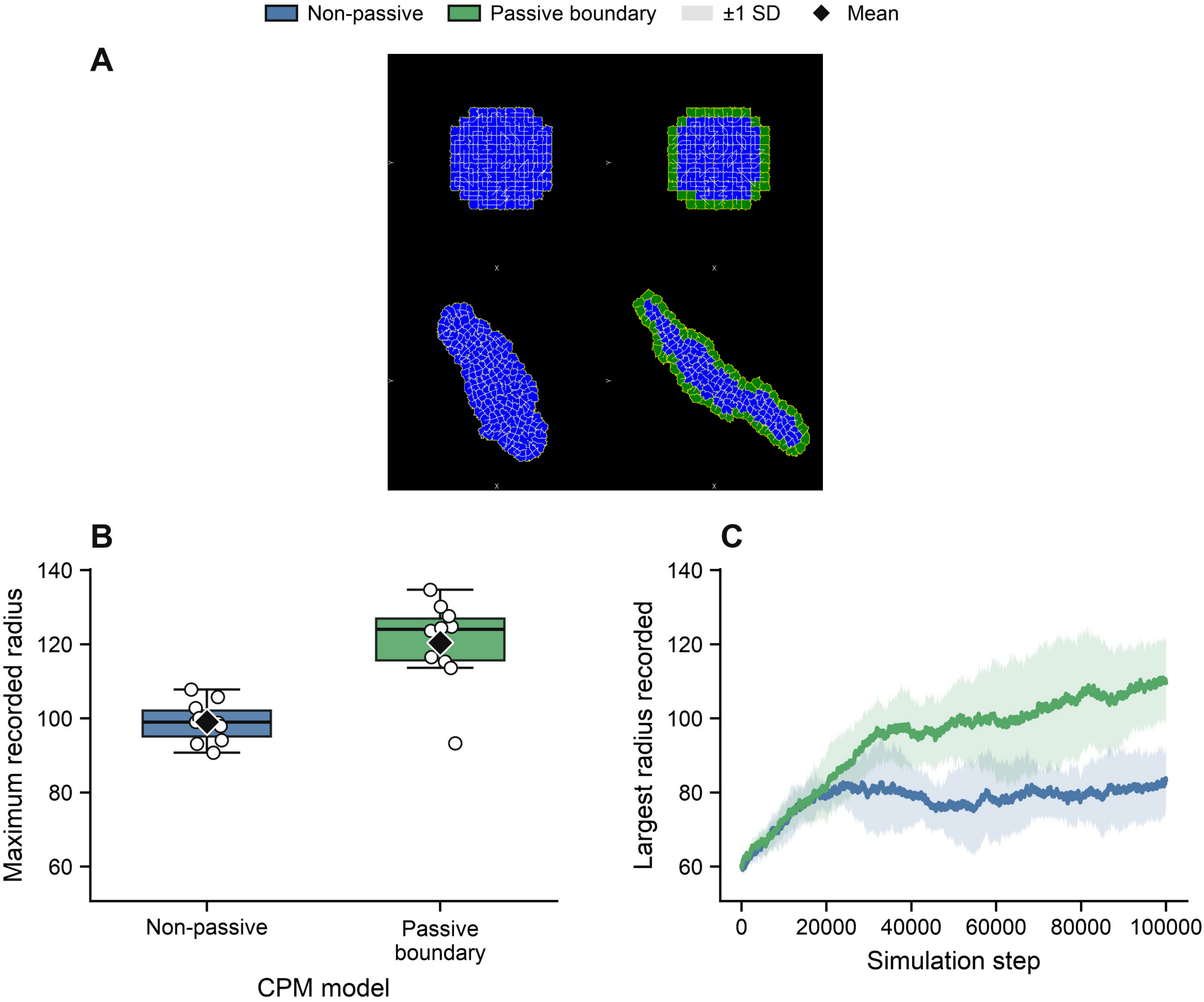

Non-passive
Passive boundary
±1 SD
Mean
A
Y
X
Y
X
Y
X
Y
X
B
Maximum recorded radius
140
120
100
80
60
Non-passive
Passive boundary
CPM model
C
Largest radius recorded
140
120
100
80
60
0
20000
40000
60000
80000
100000
Simulation step

### Fig.S6

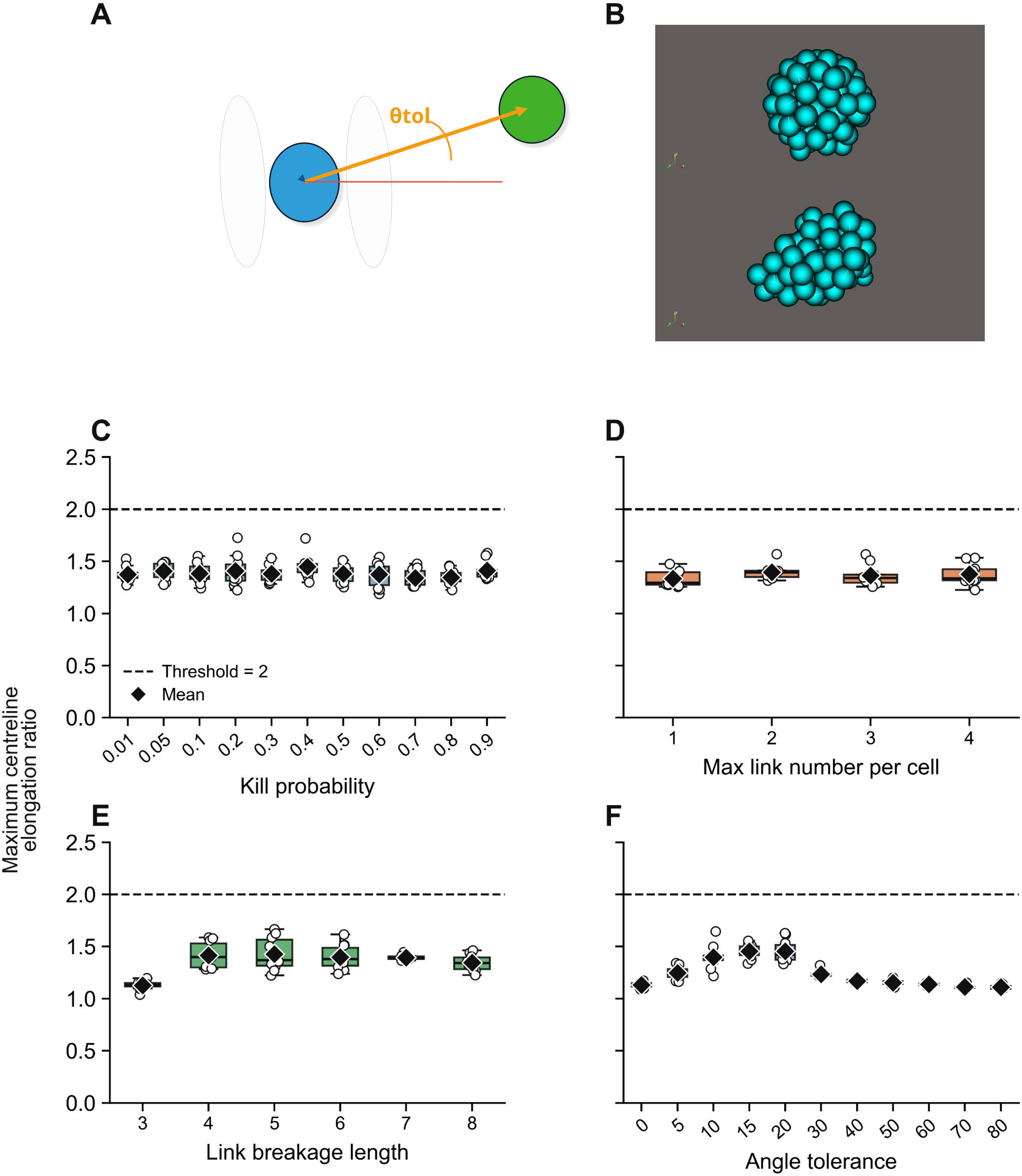

A
θtol
B
C
2.5
2.0
1.5
1.0
0.5
0.0
Threshold = 2
Mean
0.01
0.05
0.1
0.2
0.3
0.4
0.5
0.6
0.7
0.8
0.9
Kill probability
D
1
2
3
4
Max link number per cell
Maximum centreline elongation ratio
E
2.5
2.0
1.5
1.0
0.5
0.0
3
4
5
6
7
8
Link breakage length
F
0
5
10
15
20
30
40
50
60
70
80
Angle tolerance

### Fig.S7

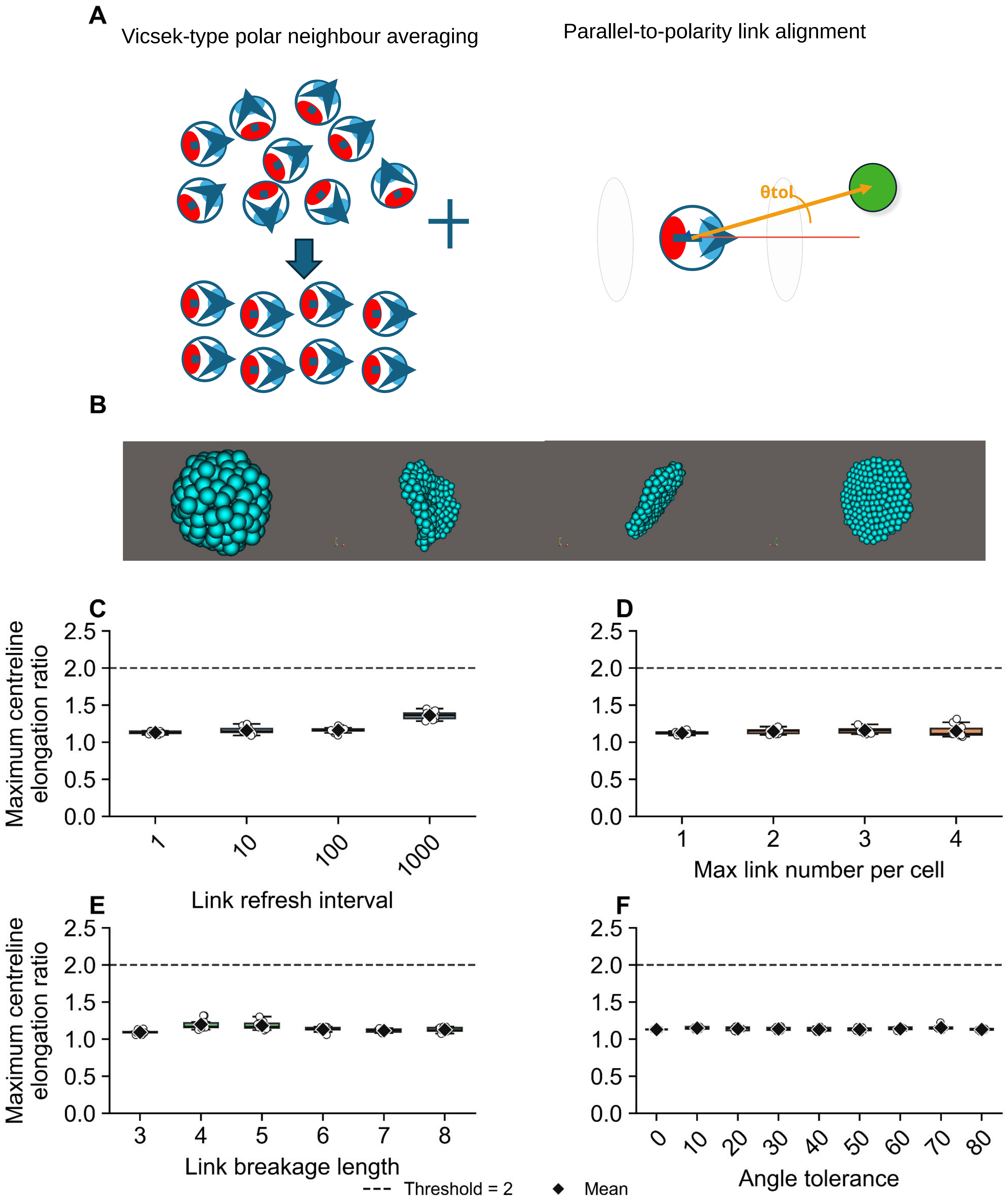

A
Vicsek-type polar neighbour averaging
Parallel-to-polarity link alignment
θtol
B
C
Maximum centreline elongation ratio
2.5
2.0
1.5
1.0
0.5
0.0
1
10
100
1000
Link refresh interval
D
2.5
2.0
1.5
1.0
0.5
0.0
1
2
3
4
Max link number per cell
E
Maximum centreline elongation ratio
2.5
2.0
1.5
1.0
0.5
0.0
3
4
5
6
7
8
Link breakage length
F
2.5
2.0
1.5
1.0
0.5
0.0
0
10
20
30
40
50
60
70
80
Angle tolerance
Threshold = 2
Mean
